# Diverse temperate bacteriophages persist in the reduced genomes of fungal endosymbionts

**DOI:** 10.64898/2026.12.22.776304

**Authors:** Caroline West, Andra Buchan, Hannah Justin, Bhuwan Abbot, Sara Field, Ngoc Dung Pham, Richard Allen White, Abigail Leavitt LaBella, Morgan Elizabeth Carter

**Affiliations:** Department of Bioinformatics and Genomics, The University of North Carolina at Charlotte, Charlotte NC; Department of Biological Sciences, The University of North Carolina at Charlotte, Charlotte NC; North Carolina Research Campus, Kannapolis NC; CIPHER Center, The University of North Carolina at Charlotte, Charlotte NC

**Keywords:** Endosymbiont, bacteriophage, codon usage, Mycetohabitans

## Abstract

Endosymbiotic bacteria must navigate intracellular challenges with limited opportunity for genetic exchange. Despite their reduced genomes, many endosymbionts retain integrated temperate phages which provide a potential mechanism for gene transfer, population control, interstrain warfare, and even genes that target a eukaryotic host. *Mycetohabitans* spp. are gram-negative endohyphal symbionts of the fungus *Rhizopus microsporus*, a known plant pathogen and opportunistic human pathogen. We previously examined 28 complete *Mycetohabitans* genomes and found predicted prophage sequences in all of them. We characterized these phages *in silico* through PHROG annotation, synteny analysis, taxonomic clustering, and codon usage bias computation. Of the 57 *Mycetohabitans* phages investigated, most are members of *Peduoviridae* and *Lindbergviridae*, with only two phages assigned to *Autographiviridae*. While these phages were all located within the bacterial chromosome, their codon usage patterns were more similar to the unessential bacterial plasmid. We present *in vivo* data for virus production in *Mycetohabitans endofungorum* through transcriptomic analysis and fluorescent microscopy. Altogether, our data supports the presence of functional temperate prophages within this endosymbiotic genus and lays a foundation for future investigations into whether and how they impact the bacterial-fungal symbiosis.

**Importance:** Endosymbiosis occurs across the breadth of life, with insect host systems being some of the most well-studied, including tripartite interactions involving endosymbiont-infecting viruses. Herein, novel bacteriophages in an endohyphal genus are studied to provide a new perspective on phage-bacteria-eukaryote interactions. All *Mycetohabitans* strains examined exhibited at least one integrated temperate phage, with individuals belonging to three different families of phages. Our data supports that these are intact prophages with historical horizontal transfer between strains, some of which putatively target tRNA loci. Codon usage suggests they are mobile elements in the bacterial genome, evolving similarly to the nonessential plasmids seen in some strains. The *in silico* and *in vivo* validation of these prophages sets the stage for further testing of genetic transfer and population control hypotheses, contributing to our understanding of outcomes from phage-bacteria-eukaryote interactions more broadly.

## INTRODUCTION

Endosymbiotic bacteria live inside diverse eukaryotic hosts, from single-celled amoeba to plant root nodules. The benefits for a symbiont and its host can include metabolic flexibility, pathogen defense, and increased nutrient availability. However, there are tradeoffs to the symbiotic lifestyle for the symbiont such as lack of gene flow, genome reduction, and the potential to accumulate deleterious mutations (1, 2). There are also the added challenges of sustaining an appropriate endosymbiont population density and maintaining the evolutionary balance of a symbiotic relationship. As organisms become more codependent, the opportunity for both genetic exchange and the correction of deleterious mutations becomes more scarce, leading to genome reduction and an obligate relationship (3).

The effects of Mueller’s ratchet have been long acknowledged in endosymbionts, with interest in how populations evade or overcome this difficulty and whether there are differences in essential and nonessential mutualists (4–6). Mobile genetic elements, maintenance of intrahost diversity and recombination genes, and adaptations to accommodate genome plasticity are all implicated in reducing the rate of deleterious mutation fixation within a population (4, 5, 7, 8). One method of horizontal gene transfer in bacteria is virus transmission especially by temperate bacteriophages that go through lysogenic stages of host genome integration and lytic stages of host lysis and dispersal. Even endosymbiont genomes can contain prophage(s), offering one avenue for genetic exchange when these integrated phage have not been lost during genome reduction as would typically be expected for parasitic DNA. In addition to offering a mechanism for genetic exchange, bacteriophage may curb endosymbiont populations through the Phage Density Model, thus contributing to the regulation of the host-bacterium symbiosis (9, 10).

Functional prophages have been characterized within the genomes of insects for the past two decades including WO in *Wolbachia* in arthropods (11) and APSE in *Hamiltonella defensa* in wasps (12). Perhaps the most well characterized example, WO is a temperate bacteriophage in the ubiquitous insect endosymbiont, *Wolbachia* (13, 14). One WO phage can move during coninfection of a host insect by multiple strains of endosymbiotic bacteria, driving genetic diversity by moving additional sequences or recombination (11, 15). The Phage Density Model was theorized based on findings in the tripartite interactions between WO, *Wolbachia*, and some host arthropods like *Nasonia vitripennis* (9). Lytic WO phages were inversely correlated with *Wolbachia* bacteria presence and cytoplasmic sterility in male hosts, supporting that WO lysis of host bacteria is triggered to reduce the reproductive impact on the insect (10). However, some WO prophages from *Drosophila melanogaster* and other hosts carry eukaryote-like cytoplasmic incompatibility factor genes and are thus involved in the opposite phenotype when present, highlighting the complexity and variation within tripartite interactions (16, 17). Another example of a phage gene directly impacting an insect host or beyond is that of the toxin-encoding APSE phage in the facultative aphid symbiont *Hamiltonella defensa* that may confer increased protection against parasitoid wasps (12, 18).

Endosymbiotic bacteria and their prophages have been successfully studied in insects to make critical discoveries, but bacteria reside in diverse eukaryotes including other animals, plants, fungi, and protists. For example, phages in a *Paraburkholderia* sp. residing in the amoeba *Dictyostelium discoideum* and a novel endosymbiont of the tubeworm *Sclerolinum annulatum* are both hypothesized to play a role in bacterial population control inside the host (19, 20). Diverse prophages are associated with the symbiotic bacteria of corals with interest in how they impact disease outcomes (21–23). And while there are many known rhizobiophages, there is still much unknown about the ecological and practical impacts on plant colonization and growth promotion (24).

While investigating the pangenome of the endohyphal *Mycetohabitans* genus, we found putatively functional prophage sequences in their reduced genomes (25). *Mycetohabitans* spp. are gram-negative bacterial endosymbionts of *Rhizopus microsporus*, a Mucoromycota fungus that can act as a plant pathogen and opportunistic human pathogen (26, 27). Though related to free-living *Burkholderia* spp., *Mycetohabitans* strains have smaller genomes and are considered a separate genus undergoing genome contraction (25, 28). Host *R. microsporus* isolates require *Mycetohabitans* for sporulation and asexual reproduction, while naturally axenic nonhost strains act antagonistically with the bacteria (29, 30). Because of their close association and the major phenotypic effects of *Mycetohabitans* bacteria on *R. microsporus,* this association has become an emerging model for investigating bacterial-fungal endosymbioses that have long been overlooked (31).

Our previously identified dataset of *Mycetohabitans* prophages grouped into two distinct clusters based on average nucleotide identity (ANI) but these did not correlate to the two named *Mycetohabitans* species: *M. rhizoxinica* (*Mrh*) and *M. endofungorum* (*Mef*) (25). Some of the questions raised by finding putative temperate phages within a genus of endofungal bacteria were: 1) what is the gene content diversity, 2) how are these phages related to known viruses, 3) have they coevolved with the bacterial or fungal genome, and 4) are they intact enough to become lytic. Thus, we investigated genomic features of these temperate bacteriophages to uncover differences and lifestyle clues, and identified where they fall in the larger landscape of bacteriophage diversity. We examined differences in codon use bias of the phages, bacteria, and the fungus. To answer whether the integrated temperate phages can enter active lytic replication into viral-like particles experimentally, we induced the phages from one strain in the lab and verified viral production, complemented with transcriptomic evidence in another strain. These experiments give insight into the evolutionary history of the tripartite interaction and lay the foundation for further studies on the phenotypic impact of the prophages.

## RESULTS

### *Mycetohabitans* prophages group into two major clusters

We previously identified putatively intact prophages in a dataset of 28 complete *Mycetohabitans* genomes and conducted preliminary ANI analysis on only the high-quality phages, which grouped into two major clusters (25). All phage loci were named according to their chromosomal order and bacterial strain, eg. the first locus in *Mef* strain B14 would be B14_phage1 (**Supplemental Table S1**). Though we went by the default 90% threshold for “high quality” in our original analysis, we had many prophages with a CheckV completeness score of >80%, suggesting that “medium quality” phages should not have been simply discarded without further assessment. While assessing completeness of the predicted phage loci, eight were flagged as being unexpectedly long (>1.5X expected length). Manual inspection of these determined that three loci had two phages integrated adjacent to each other, which we now refer to as A and B: B34 phage locus 4, B12 phage locus 1, and the single B53 phage locus (**Supplemental Figure S1**). When split at the second integrase, each of the tandem phages had an expected completeness of >86% suggesting they were separate and functional (**Supplemental Tables S1 and S2**). The other five prophage regions with a length warning are not tandem phage loci and included numerous transposable elements, commented on later.

Four geNomad predictions resulted in no CheckV quality score and typically contained pseudogenized structural tail genes near the replication machinery at the chromosome start (*dnaA*) representing false positives. Only two loci were given a low quality score, one of which is from *Mef* strain B58, includes the *dnaA* and chromosomal replication region, and was only considered 46.5% complete with high host contamination, suggesting it is also a false positive. The other in *Mef* strain B13 is a toxin-antitoxin rich region (4 putative pairs over ∼23kb) with an IS5 insertion in a key structural gene and only 31.9% completeness, suggesting a defective prophage within a mobile genetic element hotspot. Ultimately, we ended up with 57 total prophages with >80% completeness, distributed across all 28 query genomes as our data set, with each *Mycetohabitans* genome having between 1 and 4 prophages (**Figure 1A**); there were no genomes with only low-quality or zero prophage.

**Figure 1.**
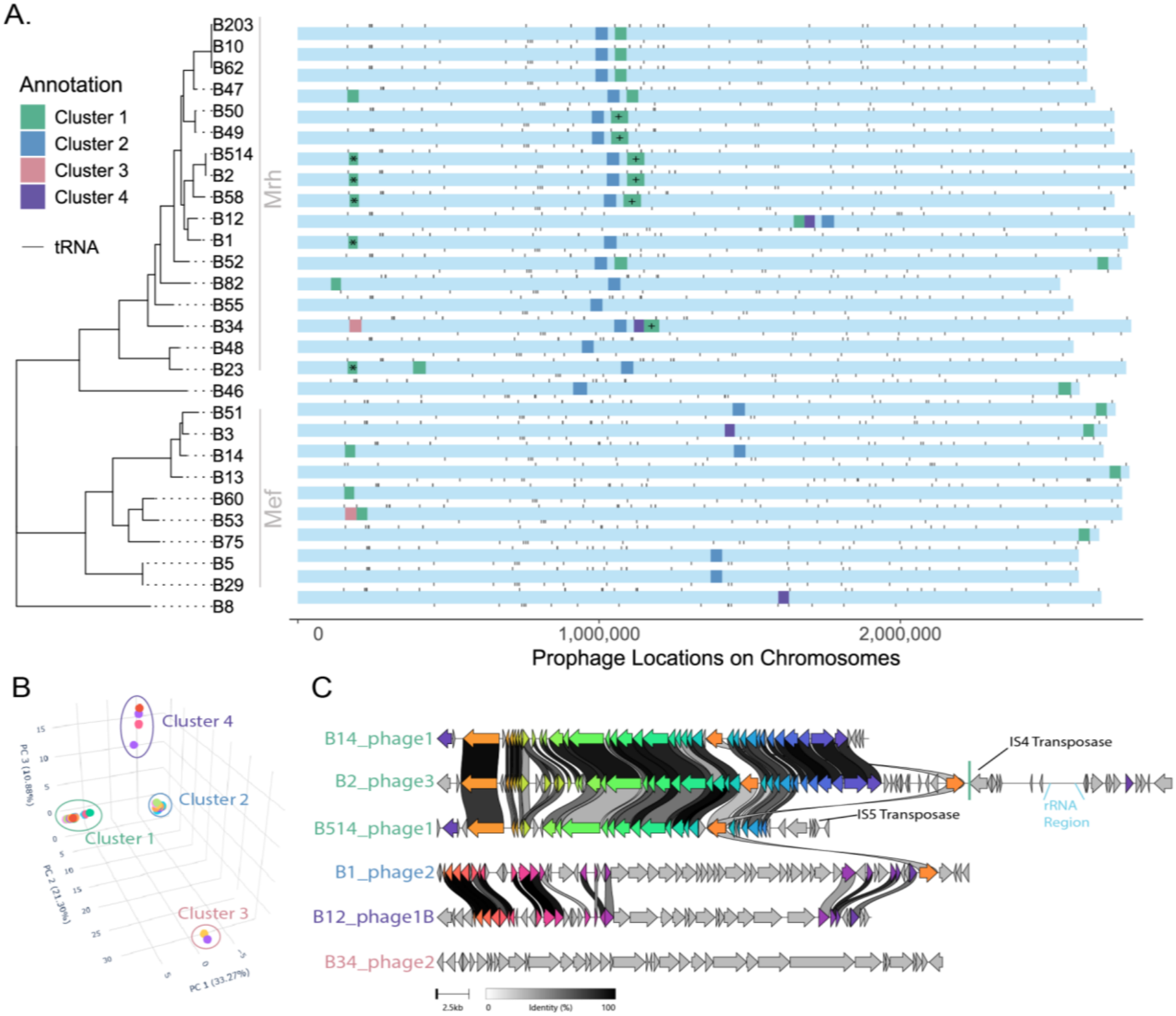
All *Mycetohabitans* strains have prophages with two major clusters shared across most strains, with some adjacent to or containing tRNAs. A) Locations of prophage regions with >80% completeness within bacterial chromosomes. Black tick marks indicate tRNA locations with above being on the forward strand and below, the reverse. Strains are ordered by whole genome phylogenetic analysis of all bacterial protein orthologs. All chromosomes start at *dnaA*. Asterisks (*) mark putatively defective phages and plus signs (+) mark inaccurately expanded phages. B) Three dimensional principal component analysis (PCA) based on PHROG annotations reveals 2 major clusters and 2 minor clusters. Interactive 3D PCA included in Supplemental File S1. C) Clinker synteny plot with a representative phage from each of the four clusters and two additional phages from Cluster 1 showing transposable element locations leading to truncation or inaccurate region prediction expansion that was manually cut at the green line before other analyses. Colored arrows represent orthologs with connections shaded by percent identity. Full synteny plots for each cluster are included as a Supplemental Files S2-5.

To further assess the gene content, functionality, and relationship of the prophages, we annotated the set of genomes with Prokaryotic Virus Remote Homologous Groups (PHROG) (32). A principal component analysis (PCA) of the PHROG annotations demonstrates two major clusters and two minor clusters, with many of the phages that were considered “medium-quality” sharing core PHROGs with related phages (**Figure 1B, Supplemental Figure S2, Supplemental File S1**). For clarity in describing related phages throughout this manuscript, we will be referring to the two larger groups as Clusters 1 and 2, and the smaller groups as Clusters 3 and 4. We conducted ANI analysis again with this larger set of 57 prophages and found that the clustering designations are consistent (**Supplemental Figure S3**). However, Cluster 4 phages grouped with Cluster 2, but show limited genome coverage as calculated by the number of fragments considered in the %ANI calculation out of the total number of fragments in the reference strain for each comparison made. For example, B46_phage1 (Cluster 2) and B8_phage (Cluster 4) share 87% ANI, but only have an aligned fraction of 0.24; the ANI value only applies to a quarter of the genome. A relationship between Cluster 2 and 4 phages does align with the PC2 and PC1 coordinate similarities seen in the PCA, with Clusters 2 and 4 mostly divergent on PC3. Cluster 2 and Cluster 4 phages have mostly distinct tail, head, and packaging PHROGs assigned to them, but share some PHROGs for nucleotide metabolism, morons, and hypothetical genes **(Supplemental Figure S2**).

### Most *Mycetohabitans* strains have a Cluster 1 phage but vary in additional phages

When we overlay cluster information onto our chromosomal locations (**Figure 1A**), we see that most strains have predicted prophage sequences from both Cluster 1 and Cluster 2. One exception is *Mef* B3 which possesses one Cluster 1 and one Cluster 4 phage. Typically, *Mrh* strains have a conserved arrangement of a Cluster 1 and a Cluster 2 phage that are separated by only ∼25kb. Within this prophage region, in B34 and B12, there is a tandem insertion of a Cluster 4 phage at the Cluster 1 phage locus.

Only five strains are missing a prophage from Cluster 1, four of which are *Mef*. *Mycetohabitans* sp. B8 is unique in only having a Cluster 4 phage though it is also more distantly related from other strains. The two Cluster 3 phages are present in similar chromosomal locations, but in relatively distantly related strains: *Mrh* B34 and *Mef* B53. The Cluster 3 prophage in *Mef* B53 has a tandem Cluster 1 prophage at the same locus.

We conducted synteny analysis of representative phages from each cluster as well as within the clusters themselves (**Figure 1C, Supplemental Files S2-5**). Cluster 2 shared some synteny with Cluster 4, though major structural genes like head proteins and terminase subunits did not reach the thresholds to be considered syntenic orthologs, again supporting a relationship between these two clusters as evidenced by ANI and PCA. The most conserved genes between Cluster 2 and 4 encode ssDNA binding proteins, hypothetical proteins, a replication initiation protein, and some antitoxin proteins. Cluster 3 did not share any synteny with the other clusters, and the Cluster 1 only shares two genes with other clusters that are annotated as a hypothetical protein and a spanin.

### Transposable elements have interrupted or modified some phage loci

Thirteen out of the 57 total phages have an annotated transposase element (TE) across six PHROG families: PHROG_151, PHROG_157, PHROG_956, PHROG_1157, PHROG_2199, and PHROG_3598. Twelve of these phages are from Cluster 1, five of which have lower completeness scores (82.8-85.63%) and appear to be truncated due to TE insertion in the 3’ end: B1_phage1, B2_phage1, B23_phage1, B58_phage2, and B514_phage1. Compared to related phages, these five are missing key head and packaging genes like the terminase large subunit and major head protein likely rendering them defective (**Figure 1C, Supplemental Figure S2**). In contrast, five single phage loci (B2_phage3, B49_phage2, B50_phage2, B514_phage3, and B58_phage4) and one from a tandem phage locus (B34_phage4B) are expanded an additional 50% or more in length, as was indicated by the CheckV length warning; B2_phage3 is shown as a representative in **Figure 1C**. Upon inspection of the original locus within the bacterial genome, these additional regions contain numerous hypothetical genes, mobile elements, an additional spanin and endolysin module, and a ribosomal RNA *rrn* operon with two tRNAs, suggesting the phage region was overextended to include host DNA. Other *Mycetohabitans* genomes with Cluster 1 phage in a similar configuration have a near-identical set of transposable elements (IS110 and IS3), *rrn* operon, and additional lysis module at this location. As an example case, comparing the region for B203_phage3 and B49_phage2 shows the presence of an IS5 element in B203 and a predicted phage region that is ∼17kb smaller despite high synteny between the two loci. Thus, we have manually revised the boundary of these prophages until the first conserved TE, because the boundary *cos* sequence is not known (**Supplemental Table S2**). This removes the host *rrn* operon from the phage region, though direct sequencing would be required for certainty about boundaries . The original and revised versions are included in synteny alignment in **Supplemental File S2**. Altogether these findings have removed 5 prophage regions from our dataset and revised the boundaries on six for our further analyses (changes annotated in **Figure 1A**).

The transposable element content and expected lytic activity is informative for interpreting how strains *Mrh* B2, B23, B47, B514, and B58 all maintain two prophage loci belonging to Cluster 1 (**Figure 1A**). For four of the strains –*Mrh* B2, B23, B514, and B58 – one copy is the TE-interrupted one noted above, while the other copy maintains the necessary structural genes expected for a temperate phage.

Within these strains, the two Cluster 1 phages per genome share 84-85% ANI but over less than one third of their genome lengths, indicating nucleotide sequence divergence even though most coding regions meet the 30% amino acid identity (AAI) threshold for orthology in synteny analysis (**Figure 1C, Supplemental Figure S3, Supplemental File S2**). The aligned regions include some structural genes such as the baseplate subunits with high homology, but other key structural genes like the tail length tape measure protein share only around 40% AAI.

*Mrh* B47 is a different case in that B47_phage1 and B47_phage3 share 94.4% ANI over 82% of their genomes, with the limited variation at the 5’ end. B47_phage1 has the expected integrase conserved in putatively functional Cluster 1 phages, but with an adjacent transposase. B47_phage3 is missing the typical integrase ORF, instead having a site-specific recombinase *xerD* ortholog. Other differences in gene content are limited to those annotated as hypothetical, a type II methyltransferase, and a HicAB-like toxin/antitoxin system (**Supplemental File S2**). Without expression data from *Mrh* B47, and with both considered high-quality (100% complete), it is difficult to determine which or whether both are putatively functional phages. Similarly the Cluster 2 phage B46_phage1 has an internal transposase in an area of toxin-antitoxin clusters and hypothetical genes, but it does not appear to disrupt any critical genes and the phage is expected to be 100% complete.

### Cluster 1 and Cluster 3 prophages are often bordered by tRNAs

Transfer RNA (tRNA) loci are common insertion points for lysogenic phages when integrating into the host genome (33). Eight of our 52 *Mycetohabitans* prophages have a tRNA within their predicted boundaries, though typically at the very 3’ end. The most common tRNA was Phe-GAA which six Cluster 1 phages have at their 3’ end: B13_phage2, B3_phage2, B46_phage2, B51_phage2, B52_phage3, B75_phage. They can be seen as the right-most green phages in **Figure 1A** within mostly *Mef* chromosomes. The tRNA overlaps the integrase annotation and has only a response regulator following them within the predicted phage region; they contain a known attP site (34). Identical Phe-GAA tRNAs are at a syntenic location in other bacterial genomes suggesting this tRNA serves as an insertion site.

B8_phage is the only one of the four Cluster 4 phages with tRNA, having a His-GTG tRNA at the very 3’ end. Finally, a cryptic Arg tRNA splits the tandem phage locus in *Mef* B53 so is adjacent to the B53_phageB from Cluster 1 and within the boundaries of phageA based on our manual split.

The start of four other Cluster 1 phages are within 70 bp of Arg-CCG tRNAs: B14_phage1, B47_phage1, B60_phage, and B82_phage1. Two other tRNAs occur just outside of some Cluster 1 phages’ predicted boundaries. B23_phage2 is the only phage adjacent to a Thr-TGT tRNA, though like Phe-GAA tRNA, this tRNA is in all bacterial strains at this locus. Another possible insertion site for the central Cluster 1 phages in *Mrh* strains in **Figure 1A** is Ile2-CAT tRNA, as this is 26 bp before the phage boundary for ten Cluster 1 prophages. In the *Mrh* B34 and *Mrh* B12 tandem phage loci, the Cluster 4 phage is between the same Ile2-CAT tRNA locus and the Cluster 1 phage. Again, this unique Ile2-CAT tRNA locus appears to be syntenic across all 28 bacterial strains. The Ile2-CAT tRNA is atypical in that it requires a modification by a tRNA lysidine synthetase to change the anticodon so it recognizes the rare codon AUA, instead of AUG.

Altogether, tRNAs are prime candidates for the integration site of *Mycetohabitans* Cluster 1 temperate phages, but we did not find evidence that they play a role in Cluster 2 phages. The two Cluster 3 phages have an Arg-CCG tRNA at their 3’ end, either just within or just outside of the predicted phage boundary suggesting a relationship with this locus for integration. Cluster 4 phages were not consistent in terms of tRNA presence or proximity. With respect to what tRNAs are commonly targeted by bacteriophages, the Phe-GAA tRNA and Arg-CCG tRNA that were observed here are also known to be associated with P2-like myophage from *Burkholderia pseudomallei* and *B. thailandensis* (35).

### Mycetohabitans integrated phage are members of Peduoviridae, Autographiviridae, and Lindbergviridae

Major capsid proteins (MCPs) are a key structural element used in maximum-likelihood phylogenetic trees to determine bacteriophage relatedness. To explore how the clusters of *Mycetohabitans* phages related to bacteriophages more broadly, we retrieved homologous MCPs from NCBI (Dec 1, 2026) using BLAST and those from well-studied bacteriophages like *E. coli* λ and T4, then generated a maximum-likelihood tree (**Figure 2A**). We see that the capsid proteins from *Mycetohabitans* phages form clades consistent with our four-cluster designations, as expected, and that predicted structural models show variation between the four clusters. Bacteriophages from Burkholderiaceae genera like *Burkholderia, Ralstonia, Trinickia* and *Paraburkholderia* are typically the most closely related to *Mycetohabitans* phages. The exception is Cluster 2, which is most closely related to phages with hosts in the genera *Bartonella* and *Gallibacterium*, both proteobacteria but of separate classes.

**Figure 2.**
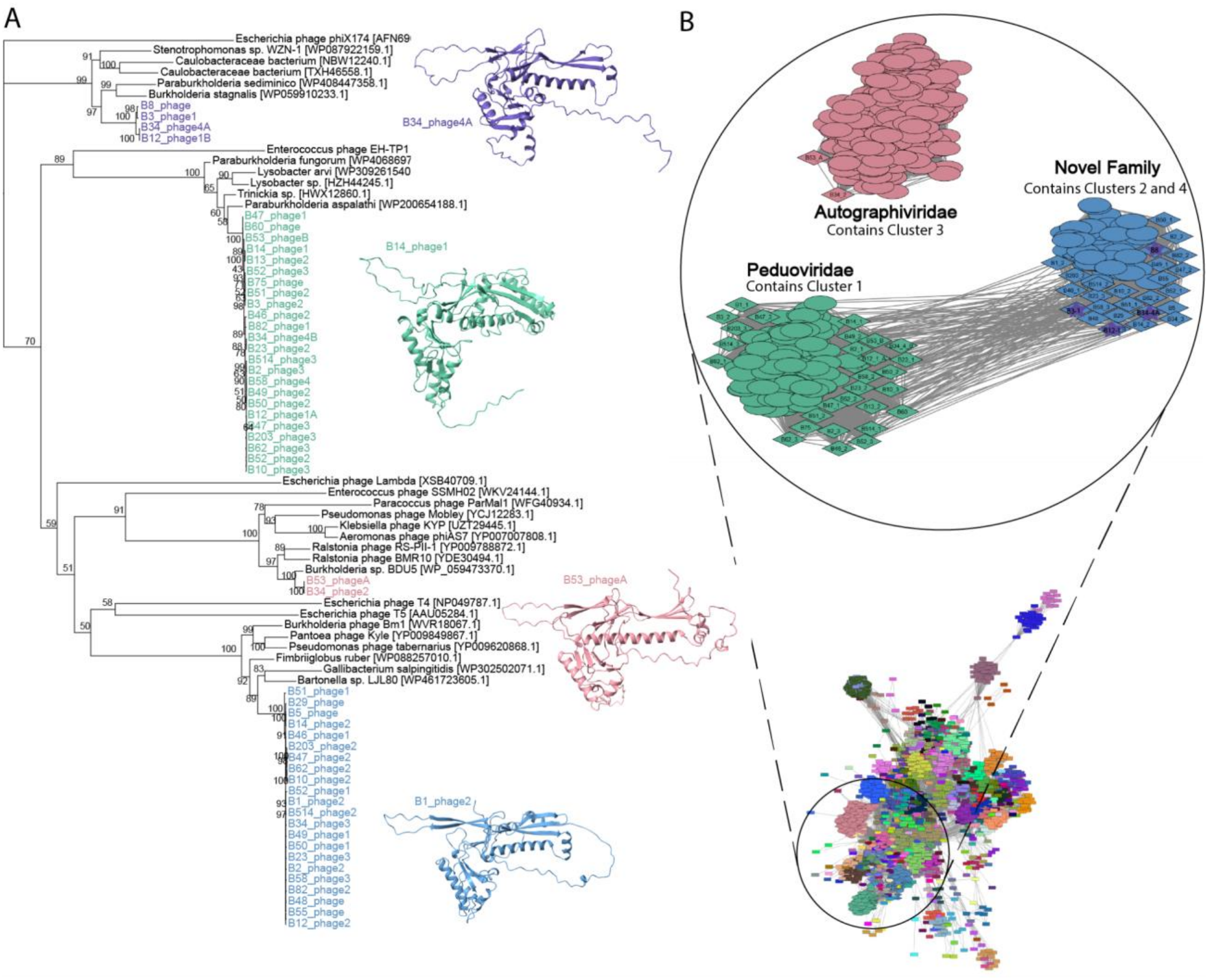
*Mycetohabitans* phages have relatives among other *Burkholderia* sensu lato bacteria and represent members of the *Peduoviridae, Autographiviridae*, and *Lindbergviridae*. A) Maximum likelihood tree constructed from phage capsid proteins of related bacteriophages revealing the four phage clusters. Bootstrap values are included with 1000 replicates and the tree is unrooted. A representative capsid protein from each cluster was modeled *in silico* and these are shown with the tree. B) Cytoscape network generated by vConTACT using a hierarchical clustering approach to group phages by shared gene content. Purple stars overlay the phages from Cluster 4 which grouped with Cluster 2 in this analysis.

Our capsid analysis is relatively limited given the incredible diversity of bacteriophages, so we used vConTACT (36) to situate the *Mycetohabitans* phages among the known lineages of bacteriophages. As expected based on gene content and integration, all *Mycetohabitans* phages were assigned to the tailed bacteriophage class, Caudoviricetes, but grouped with three different families (**Figure 2B**). Phages from Cluster 1 aggregated into the *Peduoviridae* family (novel genus 4 of novel subfamily 1) and Cluster 3 with *Autographiviridae* (*Ampunavirus*), while phages from Cluster 2 and Cluster 4 grouped with the newly named family *Lindbergviridae* and represent a relatively uncharacterized lineage of phage.

#### Peduoviridae -Cluster 1

Previously classified within the now abolished *Myoviridae, Peduoviridae* is exemplified by *E. coli* P2 and other temperate phages that have a contractile tail sheath and are found in diverse environments (37). Cluster 1 phages are closest to the putatively defective *Shewanella* phage vB_SspM_M16-3 and many related phages from *Yersinia enterocolitica* (eg. vB_YenM_42.18 and vB_YenM_06.16-2) (38, 39). The *Yersenia* phages are only lytic at room temperature and are not induced by mitomycin at higher temperatures. Other notable genera in this subfamily include *Kisquattuordecimvirus* and *Tigrvirus* from *Burkholderia* spp. (34). Related phages such as *Tigrvirus* ϕ E202 use an attB site that results in the integrase terminating at a host tRNA Phe-GAA, which aligns with some of the Cluster 1 phages (34).

#### Autographiviridae - Cluster 3

*Autographiviridae* is one of the largest families in Caudoviricetes having recently been elevated to an order (*Autographivirales*) and encompasses diverse phages typically with lytic lifestyles, though with increasing evidence of extant and ancestral lysogenic individuals (40–42). The Cluster 3 phages are likely temperate as they contain orthologs for endolysin, integrase, and a phage repressor, yet also contain a T7-like RNA Polymerase ortholog consistent with this family. Both B34_phage2 and B53_phage were further assigned to the genus *Ampunavirus*, and related to *Burkholderia* phage Bp-AMP1 (43) and *Ralstonia* phage RS-PI-1. In contrast to the *Yersinia* phages mentioned above, Bp-AMP1 shows temperature-dependent induction at 37°C, suggesting a hypothesis for the mechanism of induction by Cluster 3 phages whose bacterial hosts reside in a human pathogenic fungus (44, 45). The Cluster 3 phages are also the only two that do not have any predicted toxin-antitoxin systems, whereas the phages from Cluster 1, 2, and 4 all have at least one.

#### Lindbergviridae - Clusters 2 and 4

Finally, Cluster 2 and 4 phages group with a novel family that includes the genus *Pbunavirus,* an abundant set of *Pseudomonas* phages. Within myoviruses, *Pbunavirus* have been actively sought for their potential use in phage therapy against the human pathogen *Pseudomonas aeruginosa* and are known to use the lipopolysaccharide O-antigen as their receptor (46–48). Some Cluster 4 and Cluster 2 phages have predicted O-antigen acetylase or glycosidase genes that could contribute to superinfection exclusion if they use this same receptor strategy. This novel family was named *Lindbergviridae* in the 2025 update to the ICTV and includes the genera *Kylevirus, Tabernariusvirus, Bcepfunavirus , Pbunavirus, Wifcevirus, Myosmarvirus* and *Carpasinavirus*, though the *Mycetohabitans* Cluster 2 and 4 phage likely represent a novel genus themselves (40). Other related phages include *Xanthomonas* phages Carpasina and XC2 (49). As briefly mentioned above, many structural proteins are not highly conserved between Cluster 2 and 4 phages (<30% AAI) including the phage terminase large subunit, minor head protein, portal protein, numerous virion structural proteins and tail fiber proteins. (**Figure 1C, Supplemental Figure S2**).

Grouping into the same novel genus by vConTACT, but the low ANI fragment coverage (**Supplemental Figure S3**) promises an interesting avenue for further investigating the relationship between these two lineages.

### Codon usage of the phages are similar to *Mycetohabitans* spp. plasmids

The presence of different phage families within *Mycetohabitans* genomes and the variation in prevalence sparked the question of whether one of the phage clusters was better adapted to the *Mycetohabitans* spp. host and a more ancestral presence. One way of exploring this question is by examining the codons of the phages and comparing them to the codons of the bacterial host, and even the fungal host of the bacteria. Along with the 52 putatively functional phage, all 28 *Mycetohabitans* genomes were included in the analysis, as were 13 *Rhizopus microsporus* genomes (**Table S3**).

First, all genomes were run through Codetta to assess non-canonical codon usage (50). Resulting codon translation tables were standard, except for some bacterial genomes where the UGA stop codon could potentially have been re-assigned to tryptophan. While some endosymbiotic lineages and mitochondria have reassigned the UGA stop to tryptophan, these are much more highly reduced genomes, and the reassigned codon is present in critical genes (51, 52). Per *Mycetohabitans* genome less than 10 codons were included in the stop-to-W prediction, none of which were in essential genes. Other codon assignments were supported by hundreds to thousands of calls, suggesting this was a false positive due to low signal. Importantly, the genomes have no predicted tRNAs with a TCA anticodon.

Having resolved codon translation tables, the relative synonymous codon usage (RSCU) could be calculated. RSCU refers to how frequently codons appear relative to how often they are predicted to appear if all synonymous codons were used equally. An RSCU value of 1 indicates that a given codon is used the same amount as if synonymous codons were chosen randomly. RSCU values less than one indicate a negative codon bias where the codon is used less frequently than would be expected, and an RSCU value of greater than one indicates positive codon bias where that codon appears more frequently than would be expected.

We compared RSCU values of the fungal genome, bacterial chromosome, bacterial plasmid, bacterial chromid, and the four phage clusters using a PCA. We identified a visually distinct separation between the fungi and the rest of the groups, as expected for the variation in AT% between fungi and bacteria. Within the remaining groups, the chromosome and the chromid form distinct groups towards the top right of the PCA plot, and the plasmid and the phage form two more dispersed groups towards the bottom right of the PCA (**Figure 3A**). Phage Cluster 1 stands out for being separate from the other phages whereas the other phage Clusters 2, 3, and 4 have RSCU values that aggregate near the plasmid. The loadings for the PCA (**Figure 3B**) indicate that variation along PC1, which differentiates the fungal genomes from the rest, is driven by GC ending codons (quadrants I and IV) and AT ending codons (quadrants II and III), with the exception of AGG. This is due to the fact that the fungal genomes are AT biased, with the most preferred fungal codons being AGA (mean RSCU of 1.98) and CCT (1.81). This is opposed to the bacterial chromosomes which have strong preferences for CG ending codons including CGC (2.97) and CTG (2.72). In the case of AGG, both fungal and bacterial chromosomes avoid usage of this chromosome with mean RSCUs of 0.46 and 0.19 respectively. The phage and plasmid observations in the bottom quadrants are driven by C and A ending codons with Cluster 1 further distinguished by the C ending codons. Variation along PC2 separates the bacterial chromosome and chromid from the plasmid and phage genomes and is driven by differences in the usage of G (quadrant I) and C (quadrant IV) codons. For example, preference for TCG is strong in the chromosome (mean RSCU of 2.21) as compared to the plasmids (1.49) and phage (1.65). Similarly avoidance of CTT is weaker in the chromosome (0.44) than in the plasmids (0.80) and phage (0.79). Phages in Cluster 1 are further separated in quadrant IV, indicating an even stronger influence of C ending codons on this group. This includes a strong preference for CGC and GGC codons which have a mean RSCU in Cluster 1 phage of 3.31 and 2.50 as compared to a mean RSCU of 2.50 and 2.10 in the rest of the phage clusters.

**Figure 3.**
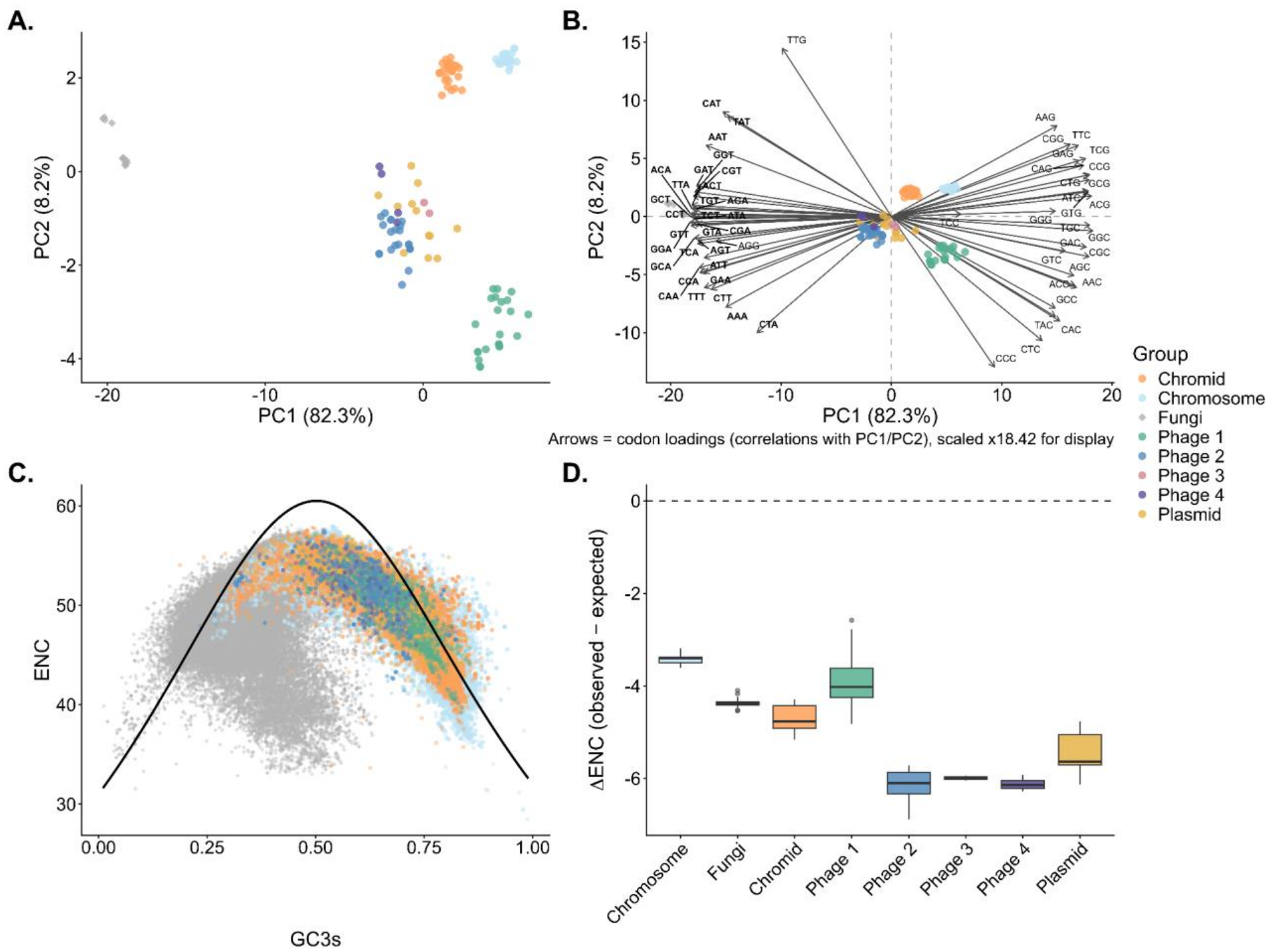
Phage codons tend to be more similar to the bacterial plasmid instead of the chromosome where the phage sequences are located. A) Simplified PCA without loadings for visual clarity shows phages in Cluster 2, 3, and 4 have very similar RSCU to the bacterial plasmid. B) PCA biplot of codon loading indicating the third-codon-position nucleotide composition is the driving force between separating the genomes by group. The placement of observations in the top-right quadrant which contains the bacterial chromid and chromosome (bacterial chromid and chromosome) is driven predominantly by codons ending in G. The fungal observations in the top left quadrant are driven primarily by AT ending codons. . C) Fungal genomes have consistently lower GC3 values and high variation in codon usage patterns as shown by the broad dispersal of fungal genes both on the Wright curve as well as under the curve. The bacterial components and phage had a higher GC3 content and clustered closer to the Wright curve, potentially indicating GC composition could explain the codon usage bias. D) Boxplot of the different groups and their ΔENC illustrate group specific patterns.

We next analyzed the effective number of codons (ENC) to assess how extreme the genomes’ codon usage are (**Figure 3C**). Ranging from 20 to 61, an ENC of 20 indicates extreme codon bias to the extent where only one codon is used for each amino acid whereas 61 is no codon bias where there is an equal chance any of the codons could be assigned compared to their synonymous counterparts. ENC is often plotted with the GC content at the third position of synonymous codons (GC3) to better understand potential effects of natural selection versus mutational pressure. Wright’s curve is a theoretical curve produced from if ENC was based on a GC3 composition driven solely by mutational bias. If points are on or near the curve, that can indicate observed codon bias is likely due to mutational bias, but if points are below the curve, that can be indicative of natural selection or other outside forces driving the codon bias (53). The fungal genes here have a much broader spread with points both on as well as below Wright’s curve (**Figure 3C**). The other 7 groups have a narrower spread towards Wright’s Curve. The group specific and separate ENC GC3 graphs (**Supplemental Figure S4**) reveal that the chromid and chromosome have a broad distribution both on and below the curve. The phage clusters are more tightly clustered around the curve with a moderate amount of points underneath the curve.

The Δ ENC is a measure of observed codons minus the number of expected codons so it can indicate how far a given gene deviates from equal usage of the synonymous codons. The Δ ENC was calculated as the observed ENC minus the expected ENC from the GC3 based on the Wright’s curve. Phage Clusters 2, 3, and 4 (**Figure 3D**) show the most negative Δ ENC indicating a stronger codon bias than the other groups observed.

Focusing further on the larger clusters of phage which could gave more statistical power, we calculated their codon adaptation index (CAI), an indicator of how closely a given set of genes’ synonymous codon preferences matches that of a reference set of genes, with higher values close to one indicating high similarity to the reference. To assess the adaptation of the phage genes to the different bacterial genomic components, we utilized all the genes on each component as the reference. We found that Cluster 1 across all three bacterial elements was significantly more adapted to the host codons than Cluster 2 (BH adjusted p value 7.6x10^-13^ via Wilcoxon test), and both Cluster 1 and Cluster 2 were significantly more adapted to the plasmid (BH adjusted p value less than 0.01 with paired Wilcoxon test) than the other bacterial components (**Figure 4A**).

**Figure 4.**
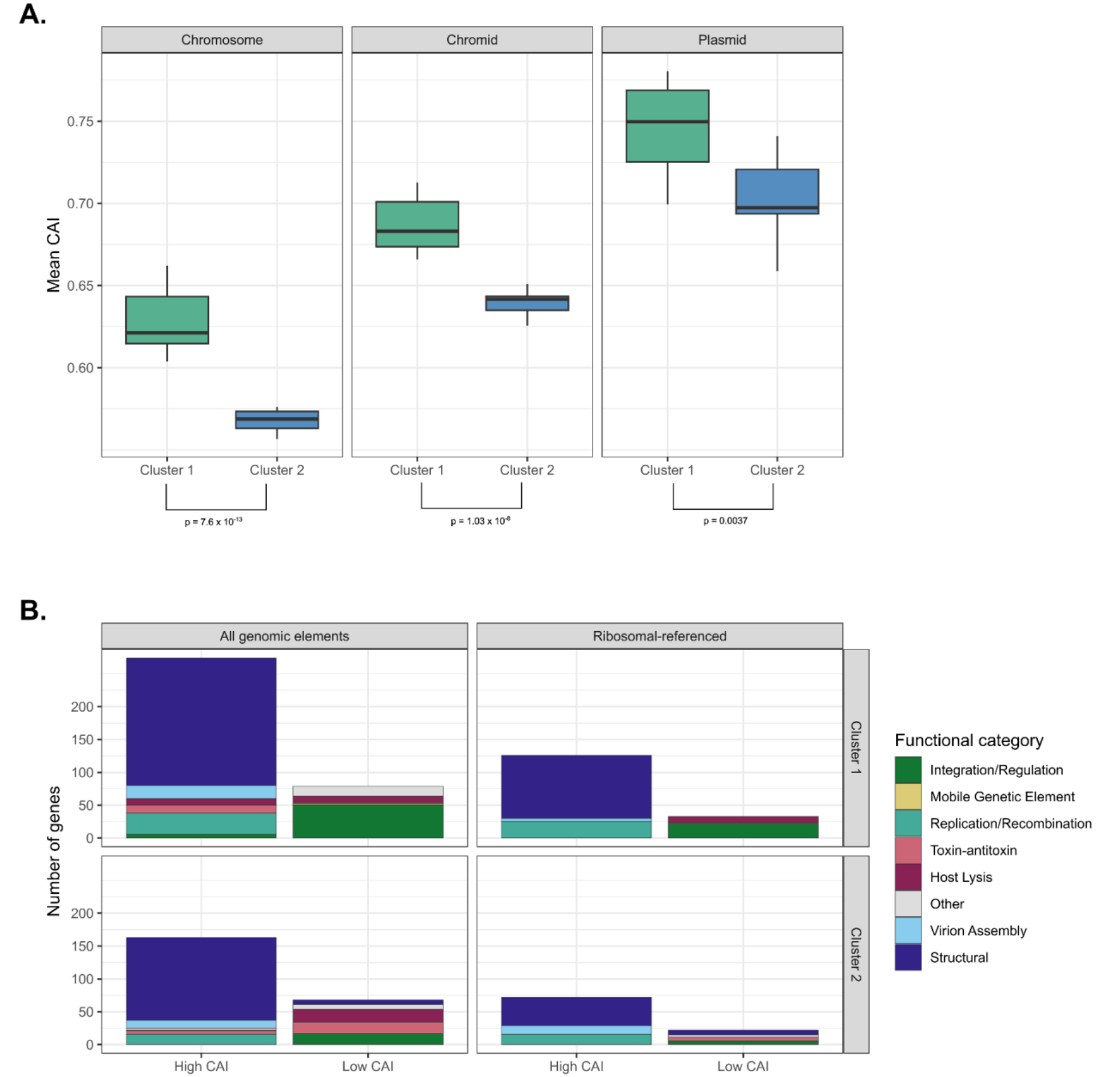
The phage genes tend to have codons more adapted to the plasmid than the other genomic elements, and the structural components (such as the head, tail, capsid, etc.) of the phage annotations have the higher CAI values than the other phage annotations. A) Phages in Cluster 1 have higher codon adaptation index (CAI) values when referenced to the bacterial chromosome, chromid, and plasmid, but both Cluster 1 and Cluster 2 have their highest CAI values relative to the plasmid. Cluster 1 also exhibits more variation within the mean CAI than Cluster 2. B) Genes encoding for elements of virion assembly have the highest CAI values relative to the CDS regions of the chromosome, as well as when referenced to the ribosomal genes found on the bacterial chromosome.

CAI is also used to estimate expression level when ribosomal genes are used as a reference because they are some of the most highly expressed genes in a genome (54). The bacterial chromosomes averaged around 80 ribosomal genes, whereas the chromids averaged about 5, and the plasmids had no ribosomal genes. We conducted an additional analysis with only the bacterial chromosome as the reference which allowed us to rank the phage genes by putative expression (**Figure 4B**).When counting the number of genes in the high CAI category (top 10% of CAI values then filtered for annotated genes excluding hypotheticals), genes with viral structural annotations constituted the highest category across all genomic elements in both clusters. Structural genes, which include tail, capsid, spike, portal, baseplate, fiber, virion structure, structural protein and tape measure, make up 76.2% of the annotation high CAI genes in Cluster 1 and 59.7% of the high CAI genes in Cluster 2. For low CAI (lowest 10% of CAI values) viral genes with annotations related to integration and regulation made up the largest category for Cluster 1 (66.7% ribosomally referenced and 38% all genomic element) whereas Cluster 2 had a more even distribution across categories for the low CAI genes.

### *Mycetohabitans endofungorum* strain B13 prophage genes are expressed in culture

Given the high predicted completeness and the differentiation from the host chromosome in codon usage, we hypothesized that these were functional temperate phages that could induce and form virions. *Mycetohabitans* bacteria are generally considered to be erratic in culturing, making typical plaque assays requiring bacterial lawns unfeasible for interrogating the temperate lifestyle of these phages (27). We sought to obtain *in vivo* evidence of phage expression by leveraging the transcriptomic data from other studies on *Mycetohabitans endofungorum* B13 (55, 56). This strain has one putative intact phage, B13_phage2, which is part of Cluster 1. We analyzed RNA sequencing data from bacteria pre- and post-contact with host and nonhost *Rhizopus microsporus* strains, focusing on the bacteriophage locus (**Supplemental Figure S5-6**). The two toxin-antitoxin modules were expressed throughout sampling conditions, as would be expected for such addiction modules and is needed for continued host survival (57). Similarly, there is consistent expression of the tRNA-Phe at the 3’ end of the phage region which is important as the only copy in the bacterial genome and suggests another selection mechanism for maintaining the temperate phage sequence integrity. Otherwise, expression of the coding region is relatively low except in postcontact samples where there are some reads mapping to a spanin ORF though they do not appear to cover the whole gene (**Supplemental Figure S5**). In a few samples where bacteria were cultured axenically, we see robust mapping of transcripts to the prophage, normalized to overall reads mapped (**Supplemental Figure S6**). The majority of prophage ORFs were significantly upregulated in samples where bacteria was cultured axenically for the longest period (93 hr), which was the control condition for physical contact with a nonhost isolate of *R. microsporus* and likely had the most nutritional stress or other inducible factors coming from higher cell density(**Figure 5**).

**Figure 5.**
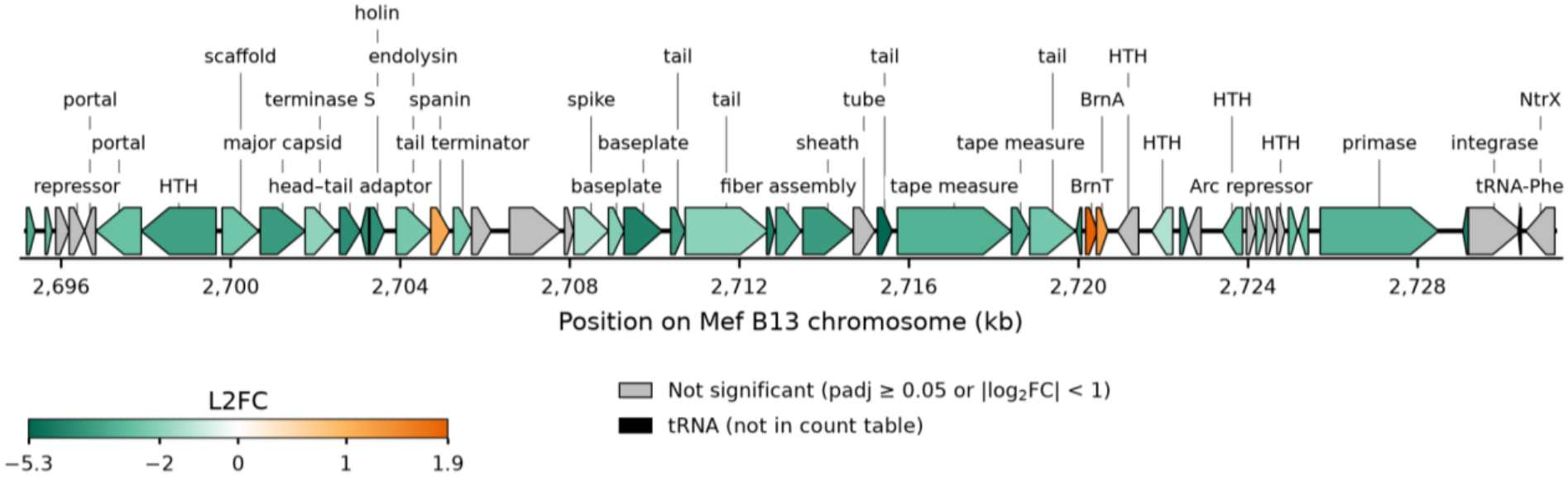
Differential expression of B13_phage2 from *Mycetohabitans endofungorum* B13 at 93 hours of culturing on solid medium, comparing contact with a nonhost isolate of *Rhizopus microsporus* to axenic bacterial culture. Down-regulation where log2 Fold Change (L2FC) is less than zero represents increased expression in axenic culture whereas upregulation represents more expression when in contact with the nonhost fungus. The significance threshold for differential expression was set at padj<0.05. Genes without a labeled annotation are hypothetical.

### *Mycetohabitans endofungorum* strain B14 produces viral-like particles

After obtaining computational support of phage induction under laboratory settings during bacterial culturing, we pursued microscopy evidence of phage production..The B14 genome has two phages, one from Cluster 1 and one from Cluster 2, which offered more possibility for successful induction. We exposed *Mycetohabitans endofungorum* B14 cultures to a 30-second burst of UV radiation to cause DNA damage expected to induce virion production. Epifluorescence microscopy (EFM) showed virus-like particles (VLPs) in filtered culture at 48 hours after UV stress (**Figure 6**). Yet, distinct VLPs representing different phage morphologies would not be differentiated at this resolution or with the general DNA stain used. Thus, it is possible that we observed only one or the other of B14’s phages, or a mixture of both, requiring subsequent experiments to determine identity and whether Cluster 1 and Cluster 2 phages have different induction conditions.

**Figure 6.**
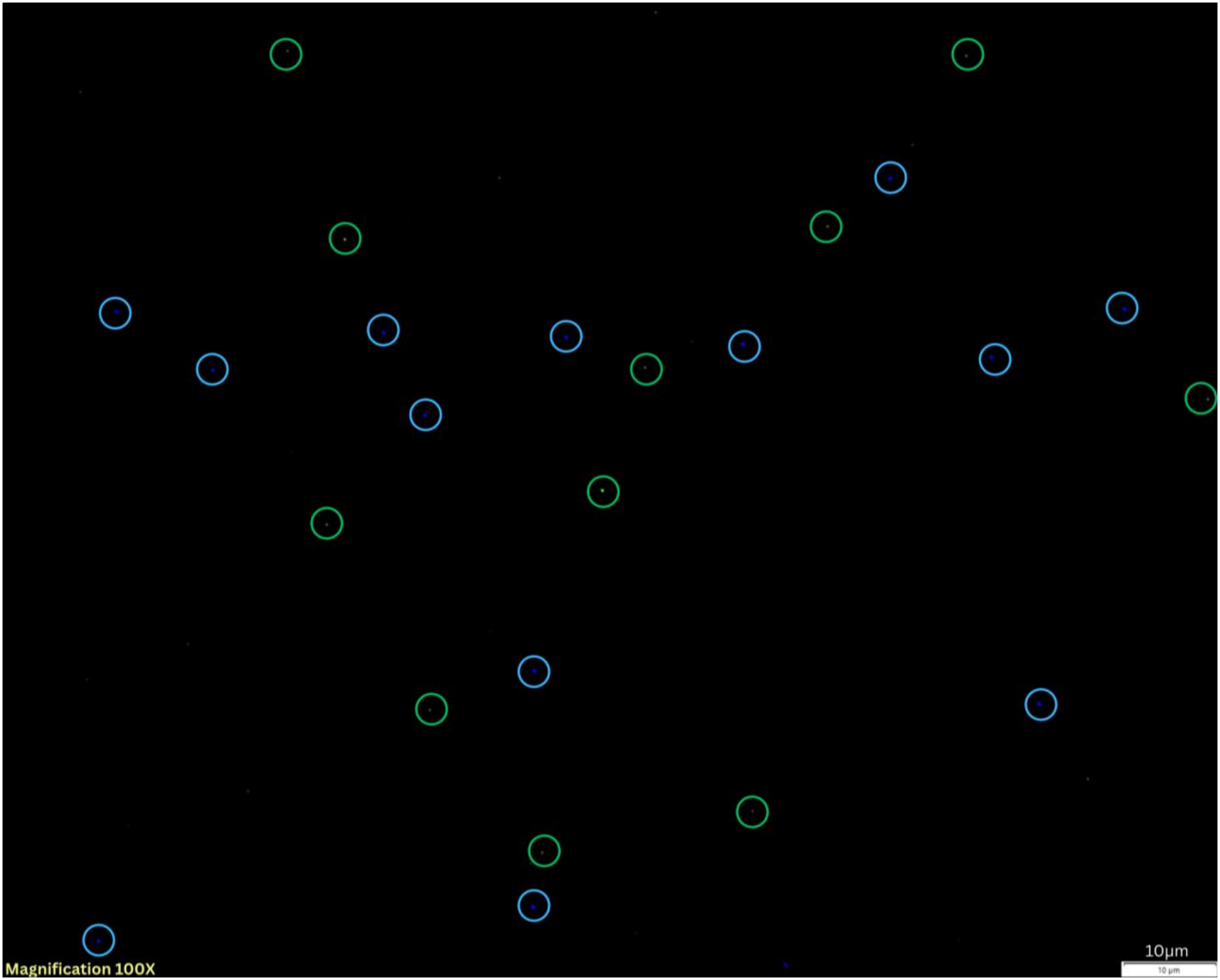
Viral-like particles (VLPs) from *Mycetohabitans endofungorum* strain B14. Epifluorescence microscopy images of B14 filtered 48 hours after UV 254 nm stress for 30 seconds. Control beads (DAPI 180 nm fluorospheres) are shown in blue and viral-like particles appear green, as stained by SYBR Gold. Circles of corresponding color were added for clarity.

## DISCUSSION

In this study, we examined 57 predicted temperate bacteriophage sequences across 28 complete genomes of endohyphal *Mycetohabitans* spp. Five of these phages are putatively defective, missing critical head and packaging genes likely due to a transposable element insertion in the 3’ end of the region. We found that the remaining 52 putatively intact phages resolve into 4 clusters based on functional annotation and phylogenetic analysis. All genomes have at least one integrated phage region with >80% completeness, with *Mrh* strain B34 having one phage of each cluster. *Mycetohabitans* phages are largely divided between two families, the *Peduoviridae* (Cluster 1) and the *Lindbergviridae* (Clusters 2 and 4). Just two *Autographiviridae* members make up Cluster 3, both of which putatively integrated into the genome at Arg-CCG tRNAs. Similarly, Cluster 1 phages have bordering Phe-GAA tRNA or Arg-CCG tRNA, but the *Lindbergviridae* phages did not have adjacent tRNAs and may use a different mechanism for integrating without significant host disruption (58) . Despite integration into the bacterial chromosome, three of the four phage clusters have similar codon usage to the nonessential bacterial plasmid, suggesting similar evolutionary histories that resemble other mobile, nonessential elements (25). Finally, we obtained transcriptomic and microscopy evidence for viral induction in *Mycetohabitans endofungorum* strains B13 and B14, respectively, setting the stage for future studies into the function of temperate phages within this endosymbiotic lifestyle.

One complexity of this study was resolving the relationship between Cluster 4 and Cluster 2 as they share commonalities evidenced by synteny and taxonomic analyses, but are also sufficiently distinct in core gene homologs to diverge in our annotation-based PCA and phylogenetic analysis of the capsid proteins. As both clusters were assigned to the same novel genus within *Lindbergviridae*, it is interesting that their structural genes are where they differ. The exceptions are the spanin and holin, tail fiber protein, and replication initiation protein which are highly orthologous. Additionally, 5’ end contains single strand DNA binding and annealing (Sak4-like) proteins adjacent to a Siphovirus Gp157 gene that are also highly conserved between Cluster 2 and 4 phages, making up a recombination module (59) . Thus, a possible explanation for the conserved regions between Clusters 2 and 4 could be a recombination event, such as those experienced by WO resulting in lateral gene transfer (11). Similarly, the APSE phages from *Hamiltonella defensa* are considered to be a mosaic of different phage families across four described modules, with some modules showing high conservation between sequenced individuals and others showing high diversity (60). Given that the conserved regions are similarly not all colocalized in the *Mycetohabitans* Cluster 2 and 4 phages, they could be further subdivided for analyses to investigate genetic changes and history.

Having established the presence of at least three different lineages of phage, we sought to evaluate their evolutionary relationships with the host by looking at codon usage. Nucleotide composition of integrated genomic elements relative to their host can indicate recency of their integration with phage codons more optimized to their host indicating an earlier integration (61). Thus, comparing the RSCU values of the phage clusters, bacteria, and the fungus can give insight into if codon preferences match between species as well as potential phage life cycle (62). Our analysis revealed that the bacterial chromosome and chromid are distinct in their RSCU from the plasmid and phage genomes, indicating that the phage genomes have similar codon preference to the plasmid despite being encoding on the bacterial chromosome. Phage Cluster 2 in particular had very similar RSCU values to the plasmid, whereas phage Cluster 1 is distinct from all bacterial replicons. Previous analyses have identified differences in codon usage between bacterial genome components (63). For example, it was found that many plasmids and chromids display less codon usage bias than the chromosome (64). This is consistent with our results where the bacterial chromosome has a higher average RSCU deviation from 1 across all codons (0.56) as compared to the phage (0.42) and then plasmid (0.36). However, when analyzing ENC, we found that the plasmid and phage components are likely under stronger translational selection as their ENC values are lower than those of the chromosome. We are the first to report codon usage in phage sequences that is more similar to a bacterial plasmid than the chromosome on which the phage genome was found.

When looking at the codon adaptation index (CAI) we saw a similar pattern in that the phage codons were better adapted to the plasmid than the other bacterial components, thus could theoretically be more highly expressed in conditions that are favorable to the expression of plasmid genes. Additionally when examining the phage genes with the top 10% of CAI values relative to the bacterial genomic components, we found that structural genes stood out as the largest category of phage genes. This finding is supported by previously published research that also found that phage codons from structural components such as the viral head and tail were more highly adapted to their host than other genes. One rationale for this finding could be that there could be more selection in translating these genes because they must be made in large quantities during the lytic part of the phage lifestyle (65). Furthermore, previous studies have found differences in the CAI values in the early versus late viral genes where early refers to genes required for the early steps of phage interaction with the host such as integration whereas late refers to genes necessary for the later part of the viral lifecycle such as structural genes and lytic components (66). This is consistent with our findings that the top 10% of CAI values from phage genes were structural (late genes) and the bottom 10% for Cluster 1 were for integration (early genes). The Cluster 1 findings suggest that this group of phage may have integrated earlier into *Mycetohabitans* strains and may have a more temperate lifestyle than Cluster 2 (67). Cluster 2 had similar results for the high CAI genes but there was not as clear of a trend for the low CAI genes in Cluster 2. Overall the differences in the codon usage across RSCU and CAI for Clusters 1 and 2 support the other findings in this study that these are distinct types of phage with different integration timelines into their host as well as different core machinery and phage lifestyle.

Consistent with a more ancestral integration into *Mycetohabitans*, at least one Cluster 1 phage was present in the majority of *Mycetohabitans* genomes. In contrast, Cluster 3 phages were only present in two unrelated strains *Mrh* B34 and *Mef* B53, supporting a conclusion that horizontal transfers occur and these are more recent additions to the genome. Yet, our general underrepresentation of complete *Mycetobatians* genomes from the southern hemisphere and overrepresentation of samples from Eastern Asia and the United States is insufficient for drawing broad conclusions about global diversity and gene flow (25, 68, 69). The fungal host of strain B34 was isolated from pack rat dung in California, while the host of B53 is from soil in South Africa. However, additional support for temperate phage movement also comes from the differences in locations for Cluster 1 phages that do not align with host bacterial phylogenetic relationship. An example of this is B14_phage1, which is not syntenic with the Cluster 1 phages of closely related bacterial strains like *Mef* B13. That many of the phages have integrases and lysis modules further supports a temperate lifestyle being viable. Thus the ability for bacteriophages to move within and between clonal populations of *Mycetohabitans* strains, possibly during mixing events like co-colonization or mating, remains an intriguing hypothesis for genetic exchange in these endosymbionts. Furthermore, as methods for culturing and manipulating *Mycetohabitans* improve, induction, sequencing, and transmission electron microscopy imaging of phage from numerous strains will become more viable for investigating this hypothesis (70).

An alternative potential role of bacteriophages in *Mycetohabitans* is for phage activation to keep populations in check while occupying fungal hyphae. One line of evidence informing this hypothesis is the viral-like particles produced by *Mef* B14 and the increased transcripts for B13_phage2 coding regions *in vivo* during prolonged axenic culturing. Though the host is not involved in this condition, and we do not see phage induction in conditions with fungal presence, it is likely that the bacterial density was highest at this timepoint, possibly triggering the lytic cycle of the phage. There is numerous evidence in other bacteria for bacterial-density triggered lysogenic to lytic switches, tied to quorum sensing, biofilms, and stationary phase (71). Anecdotally, while completing our studies we have observed that *Mycetohabitans* strains do not readily form lawns on solid media or grow beyond optical densities of ∼0.5-1 in liquid culture, suggesting there are undescribed mechanisms for quorum sensing and density control. Balancing a bacterial load in the host eukaryote is considered a critical part of maintaining a mutualism and not triggering an immune response (20, 72). Another hypothesis to investigate is whether temperature changes induce phage production, given the varied niches that *R. microsporus* occupies and that related phages have temperature-dependent lytic activation (39, 44). Ultimately, tests of different stresses and induction outcomes would provide more insight into the biological role of these phages within the tripartite symbiosis.

## MATERIALS AND METHODS

### Viral element identification and annotation

Viral elements were previously identified with geNomad v1.11.1 (73) in the individual replicons of complete genomes of *Mycetohabitans* spp., (25)where they were named by bacterial strain that they came from such as B34 or B13 and sequential order in the genome (B34_phage1, B34_phage2, etc.). CheckV v1.1.1 (74) was run on all predicted phages from geNomad to assess for quality of predicted phage sequences. Out of all the predicted prophage sequences, 8 of the geNomad sequences received a CheckV warning for the contigs being greater than 1.5x the expected genome length and had to be manually revised.

### Genome annotation

Open reading frames within the prophage genomes were identified and annotated with the default parameters with MetaCerberus v1.4.0 (75) using FragGeneScan(76) against all available databases: KEGG/KOfam (77), VOG (78), TIGRFAM (79), PVOG (80), PHROG (32), PGAP (81), PFAM (82), COG (83), and FOAM (84). Metacerberus also produced the three-dimensional principal component analysis (PCA) plot. tRNAscan SE v2.0.13 (85) was used to identify tRNAs throughout the genomes. It was run with general settings plus the -B flag for the bacteria and phages and –scan-mode=Full to include all predictions. This allowed for comparing tRNA genes across the various organisms including the bacteria with the phage region and separately for the bacteriophages. Clinker v0.0.32 (86) was used to compare synteny between prophage genomes.

### Bacterial Phylogenetic Analysis

Protein fasta files from the 28 *Mycetohabitans* genomes were analyzed with OrthoFinder v2.5.5(87) to identify single-copy core orthogroups. Orthogroup amino acid sequences were aligned with MAFFT v7.526 (88) and the resulting alignments were trimmed with trimAl v1.5(89), both with default parameters. Sequences were concatenated and used to build a maximum-likelihood phylogeny with IQ-TREE v3.0.1(90), using the model finder option limited to protein models and including 1,000 ultrafast bootstrap approximations.

### Viral Phylogenetic Analysis and Taxonomy

Average nucleotide identity analysis was done with FastANI v1.33(91) using a fragment length of 500 and compared all to all, then visualized in R. Coverage was calculated by dividing the number of fragments aligned, by the possible number for the reference genome for each comparison. Similar major capsid proteins (MCPs) to each cluster were obtained using BLASTp. MCPs were selected at random from BLASTp results against a representative phage from each cluster. MCPs from “benchmark” phages (i.e. Escherichia phage Lambda, Escherichia phage T4, Escherichia phage T5, Escherichia phage PhiX174) were added as outgroups. MCP amino acid sequences from all phages, neighbors, and outgroups were aligned globally using MAFFT v7.526 (88) with 1,000 iterations. A maximum likelihood tree was created using IQ-TREE v2.2.5 (90) with 1,000 bootstrap replicates. ColabFold v1.6.3 (92) was used to obtain MCP protein structures for a representative phage in each cluster. Taxonomy of phages was determined with vConTACT3 v3.0.0b65 with database version 220 (93). Cytoscape v3.10.5 (94) was used to visualize the taxonomic network. First neighbors of all phages were selected and visualized at a larger magnification within Cytoscape.

### Codon Identification and Usage Calculations

Fungal genomes were downloaded from NCBI or retrieved from metagenome assemblies from a previous study (68); all genomic data accession numbers used are listed in **Table S3**. Fungal coding sequences for codon analysis were generated using Funannotate v1.8.1 (95). The “predict” mode in funannotate was run with GeneMark models v 4.72 (96) on masked fungal genomes. Based on the availability of sequencing data at the time, 13 fungal hosts were included.

Codetta v0.5.1 (97) was used to identify whether coding the phage sequences follow standard codon assignments. Relative synonymous codon usage (RSCU) was calculated using a custom python script that will input a gff or genebank file and return the species-level codon use patterns as well as the RCU PCA with a custom R script using R packages Biostrings v2.74.1 (98), dplyr v1.2.0 (99), ggrastr v1.0.2 (100), ggrepel v0.9.8 (101), svglite v2.2.2 (102), and patchwork v1.3.2 (103). This was calculated separately for fungal genomes, each category of bacterial replicon, and prophages. GC3, ENC, and Wright curve analysis were also analyzed with a custom R script with the R package cubar v1.2.0 (104).

The bacterial genomic replicons were individually processed with Inteproscan v5.77-108.0 (105). As the plasmid had zero ribosomal proteins, and the chromid had very few, the initial CAI analysis was run based on total available coding regions. The phage codons used the plasmid, chromid, and chromosome codon pools as the reference to determine how well the phage codons were adapted to the various components of the bacterial genome. Next, the CAI analysis was conducted solely on the chromosome, and it used ribosome genes as a reference by filtering the results from Interproscan.

Codon Adaptation Index (CAI) was calculated with EMBOSS v6.6.0.0 (106) by creating the reference codon usage table from Emboss cusp separately for all the bacterial strain genomic components (plasmid, chromid, and chromosome). Then all the phages were matched with their corresponding bacterial strain to calculate the CAI with Emboss.

### Transcriptomic Analysis

Paired-end RNA-seq reads associated with BioProjects PRJNA351268 and PRJNA384016 were downloaded from the NCBI Sequence Read Archive (SRA) using SRA Toolkit v3.1.0 (55, 56). Read quality was assessed with FastQC v0.12.1 (107) and MultiQC v1.21 (108). Adapter sequences and low-quality bases were removed with BBDuk from BBTools v37.62 (109). The cleaned reads were checked again with FastQC and MultiQC, then pairs were aligned to the complete genome of *Mycetohabitans endofungorum* strain B13 using Bowtie2 v2.5.3 (110). Alignments were filtered with SAMtools v1.19 (111) using samtools view -F 2316 and subsequently sorted and indexed .bam files were generated using SAMtools. Per-base read depth across the prophage region of the chromosome (positions 2,695,190– 2,731,246; 36.1 kb) was computed with samtools depth. To account for differences in sequencing depth between libraries, depth was normalized to library size:

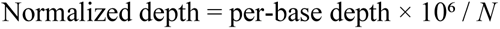

Here, *N* is the number of primary mapped reads per sample (samtools view -c -F 0x904), counted over the chromosome and the chromid. Normalized depth is reported as reads per million mapped reads. For differential expression analysis, paired-end fragments were assigned to annotated coding sequences using featureCounts from Subread v2.1.1 (112) with the options -p --countReadPairs -O -M --fraction. These settings enabled fractional assignment of multi-overlapping and multi-mapping fragments, accounting for the small gene sizes and clustering of genes within the prophage region. Fractional counts were rounded to the nearest integer using R’s round() function before analysis with DESeq2 v1.50.2 (113).

Significantly differentially expressed genes were defined by adjusted p < 0.05 and an absolute log₂ fold change ≥ 1. Phage coverage and differential expression figures were finally generated using Biopython v1.88 (114), DNA Features Viewer v3.1.5 (115), and Matplotlib v3.11 (116).

### Phage Induction and Isolation by Tangential Flow Filtration

*Mycetohabitans endofungorum* strain B14 was isolated from *Rhizopus microsporus* host by tissue disruption and filtering through a 2.7 µm filter onto King’s medium B (KB) with 1% agar (25). Cultures were incubated at 28°C unless otherwise stated. Bacteria were subcultured into fresh KB broth and grown until an optical density at 600 nm of 0.5-0.7 was reached. Cells were then washed and resuspended with 10 mM MgCl_2_ before exposure to UV 254 nm for 30 seconds. The bacteria were pelleted and resuspended in fresh KB broth. After 48 hours of incubation and shaking at 200 rpm, cultures were centrifuged to pellet bacterial cells. Supernatant was first filtered through 0.6 uM polyvinylidene fluoride (PVDF) membrane filters to capture larger debris, followed by subsequent filtration through 0.45 μM and 0.22 μM PVDF membrane filters to separate phage from remaining host cells. Each filtration step was completed twice to minimize host carryover. Filtered samples were ultraconcentrated using 15 mL Amicon Ultra Centrifugal Filters with 30 kDa MWCO regenerated cellulose membranes (Millipore, Cat no. UFC9030) and stored at 4°C.

### Epifluorescence Microscopy Sample Preparation & Imaging

Concentrated aliquots were first fixed to 2% with 25% EM grade aqueous glutaraldehyde (Fisher, Cat no. 50-262-23) and incubated for thirty minutes at 4°C in a light-protected container. Fixation was quenched using 0.5 mM EDTA, and fixed samples flash frozen for storage at -80°C until use. Per slide, 10 μL of fixed sample was removed from its parent tube, mixed with SYBR gold nucleic acid stain (Invitrogen, S11494), and allowed to stain at room temperature in a light-protected container for fifteen minutes. Stained samples were mixed with ascorbic acid antifade solution (0.22 uM-filtered 10% ascorbic acid in 1× PBS) and 180 nm DAPI fluorospheres for phage size reference. Resulting samples were wet-mounted on poly-L-lysine coated slides and covered with glass coverslips. Coverslip edges were sealed with a polymer coating and allowed to dry at room temperature for five to ten minutes in a light-protected container. Bead-only controls received the same treatment steps with nuclease-free water as a substitute for induced sample. All slides were imaged on an Olympus IX83 inverted fluorescence microscope at 100X with Texas Red, DAPI, and Fluorescein (FITC) filter cubes. CellSens Dimensions experiment automation was used to take extended focal range images with all three filters at multiple experimenter-defined points per slide. Images were kept if they included at least one Sybr-stained virus-like particle (VLP) and one DAPI reference bead for size comparison. Particles were classified as VLPs by character traits such as mean diameter (100-300nm) and spheriticity, and used as a visual confirmation of the presence of phage.

## ACKNOWLEDGEMENTS

This work was supported by start-up funding from UNC Charlotte and a National Science Foundation grant (CDP-2541782) to MEC and stipend support from the UNC Charlotte Division of Research to NDP and the Office of Undergraduate Research to SF. The authors thank David Baltrus (University of Arizona) for critical discussion of data analysis and the UNC Charlotte University Research Computing group for computational resources. Claude (Anthropic) and Gemini (Google) were used to develop code for analyses, with human oversight of scripts and outputs.

## DATA AVAILABILITY

All sequencing data was previously generated. Genomic DNA accession numbers are listed in Table S3, and transcriptomic data is from BioProjects PRJNA351268 and PRJNA384016. All scripts and code used are available at <u>github.com/cartercharlotte/Mycetohabitans-phage</u>. Supplemental files S1-S5 are available on Zenodo at 10.5281/zenodo.25537559.

